# Heptamethine Cyanine-Chitosan Nanoparticle delivery of Rel A Inhibitor in Glioblastoma

**DOI:** 10.64898/2026.12.10.772989

**Authors:** Woohyun Kim, Seokyoung Yoon, Hongqiang Wang, Tesfahun Dessale Admasu, Kalyane Dnyaneshwar, Miguel Eduardo Tusa Lavieri, Michelot Michel, Liron Israel, Jeremy D. Rudnick, Ramachandran Murali, John S. Yu

**Affiliations:** Department of Neurosurgery, Cedars-Sinai Medical Center, Los Angeles, CA 90048, USA; Department of Neurosurgery, University of Chicago, Chicago, IL, USA; Department of Neurosurgery, University of Pennsylvania, Philadelphia, PA, USA; Kairos Pharma, Ltd., Los Angeles, California, USA

**Keywords:** glioblastoma, RelA nuclear translocation, nuclear factor kappa B, pharmacodynamic target engagement, chitosan nanoparticles, nose-to-brain delivery, intranasal administration, pharmacodynamics

## Abstract

Constitutive nuclear factor kappa B (NF-κB) signaling contributes to glioblastoma progression, but systemic inhibition of this pathway may compromise normal immune function. We therefore tested whether an inhibitor of RelA nuclear translocation, CRL1101, could be delivered intranasally to intracranial tumors. CRL1101 was formulated in heptamethine cyanine-modified chitosan nanoparticles by ionic gelation. The nanoparticles had a Z-average hydrodynamic diameter of 218.9 nanometers, a polydispersity index of 0.223, and a zeta potential of +14.5 millivolts. In murine glioma cells, fitted half-maximal inhibitory concentrations were similar for free and encapsulated drug, whereas encapsulation lowered fitted residual viability from 36.7% to 5.9%. In mice bearing orthotopic tumors, near-infrared imaging after intranasal dosing showed cranial enrichment of carrier-associated signal, and imaging of excised brains showed overlap between carrier-associated and tumor-associated fluorescence. Intranasal CRL1101 treatment is associated with lower intratumoral RelA nuclear localization. Nanoparticle treatment prolonged survival relative to untreated controls (unadjusted log-rank P = 0.0428), with four of seven treated animals alive at day 90. These results identify a brain-directed formulation that engaged its intended target within intracranial tumors and prolonged survival in an orthotopic glioma model, associated with sequestration of RelA in the cytosol and reduced nuclear activation of the NF-κB pathway.

## Introduction

Glioblastoma (GBM) is the most common primary malignant brain tumor in adults, with a reported 5-year relative survival rate of 6.9%.^1^ Median survival was 14.6 months in the landmark radiotherapy–temozolomide trial.^2^ Tumor heterogeneity, infiltration, resistance, and the blood–brain barrier (BBB) complicate treatment.^3,4^ The BBB restricts most small-molecule drugs and nearly all large-molecule therapeutics.^5^ Strategies intended to circumvent this barrier- systemic dose escalation, BBB disruption, and intracranial delivery- can entail toxicity, procedural risks, or uneven distribution.^6,7^ Intranasal administration offers access through olfactory and trigeminal pathways and may limit systemic exposure^8,9^ although delivery by this route depends on the formulation and on nasal transport and clearance.^10,11^Nuclear factor-kappa B (NF-κB) signaling contributes to tumor-cell survival, inflammation, and treatment resistance.^12,13,14^ Activation of IκB kinases releases NF-κB complexes containing RelA from cytoplasmic inhibition and allows nuclear entry^16,17^ and NF-κB-dependent IL-8 regulation has been linked to glioma angiogenesis and progression.^15^ Clinical translation of NF-κB-directed therapy has nevertheless been difficult: Vorinostat plus bortezomib showed insufficient activity in recurrent GBM,^18^ and a sulfasalazine trial was terminated for limited activity and safety concerns.^19^ These outcomes do not establish a common cause of failure, but the normal immune functions of NF-κB provide a rationale for confining inhibition to the tumor rather than the whole organism.^16,20,21,22^

CRL1101 binds RelA, inhibits its nuclear translocation, and reduces growth in a breast cancer xenograft; its effects on other NF-κB family members and on normal immunity remain incompletely characterized and brain-tumor exposure after systemic administration is unknown.^23^ IMP3-dependent p65 translation promotes glioma-cell migration, further supporting investigation of RelA-directed treatment in this disease.^24^ Intranasal delivery has extended survival with cell-based therapy in experimental brain tumors and has achieved target-gene knockdown with nucleic acid therapy in the brain.^25,26^ and we therefore examined this route for CRL1101. We formulated CRL1101 in heptamethine cyanine (HMC)-modified chitosan nanoparticles because chitosan supports mucoadhesive intranasal formulation.^27,28^ and HMC fluorescence permits imaging of the carrier.^29^ Organic anion-transporting polypeptides (OATPs), albumin, and endocytosis have been implicated in the uptake of HMC dyes, but their roles in this formulation remain untested.^29,30^

We characterized the formulation, measured brain- and tumor-associated fluorescence after intranasal dosing, quantified the intratumoral nuclear-to-cytoplasmic distribution of RelA, and followed survival; we then asked whether RelA localization was associated with survival in individual animals.

## Results

### Nanoparticle Design and Physicochemical Characterization

HMC–chitosan–CRL1101 nanoparticles were prepared by ionic gelation, using chitosan, sodium tripolyphosphate (TPP) as a cross-linker, HMC, and CRL1101. This approach uses the electrostatic interaction between cationic chitosan and anionic TPP to generate stable nanoparticles while encapsulating CRL1101 and incorporating the fluorescent HMC moiety. Transmission electron microscopy (TEM) showed spherical nanoparticles with a uniform size distribution and electron-dense cores, consistent with nanoparticle formation (Figure 1A, B). Dynamic light scattering (DLS) analysis showed a Z-average hydrodynamic diameter of 218.9 nm; the software-reported diameter for the dominant intensity population was 271.3 nm (95.0% of scattering intensity), and the polydispersity index (PdI) was 0.223 (Figure 1C). The 271.3 nm value describes the reported population diameter rather than the visually estimated mode of the plotted distribution. A minor secondary peak at 4248 nm, representing 5.0% of scattering intensity, was attributed to a small aggregate fraction. Particle size is relevant to nasal transport and clearance, but these measurements alone do not establish the fraction of nanoparticles that reaches the brain.

**Figure 1.**
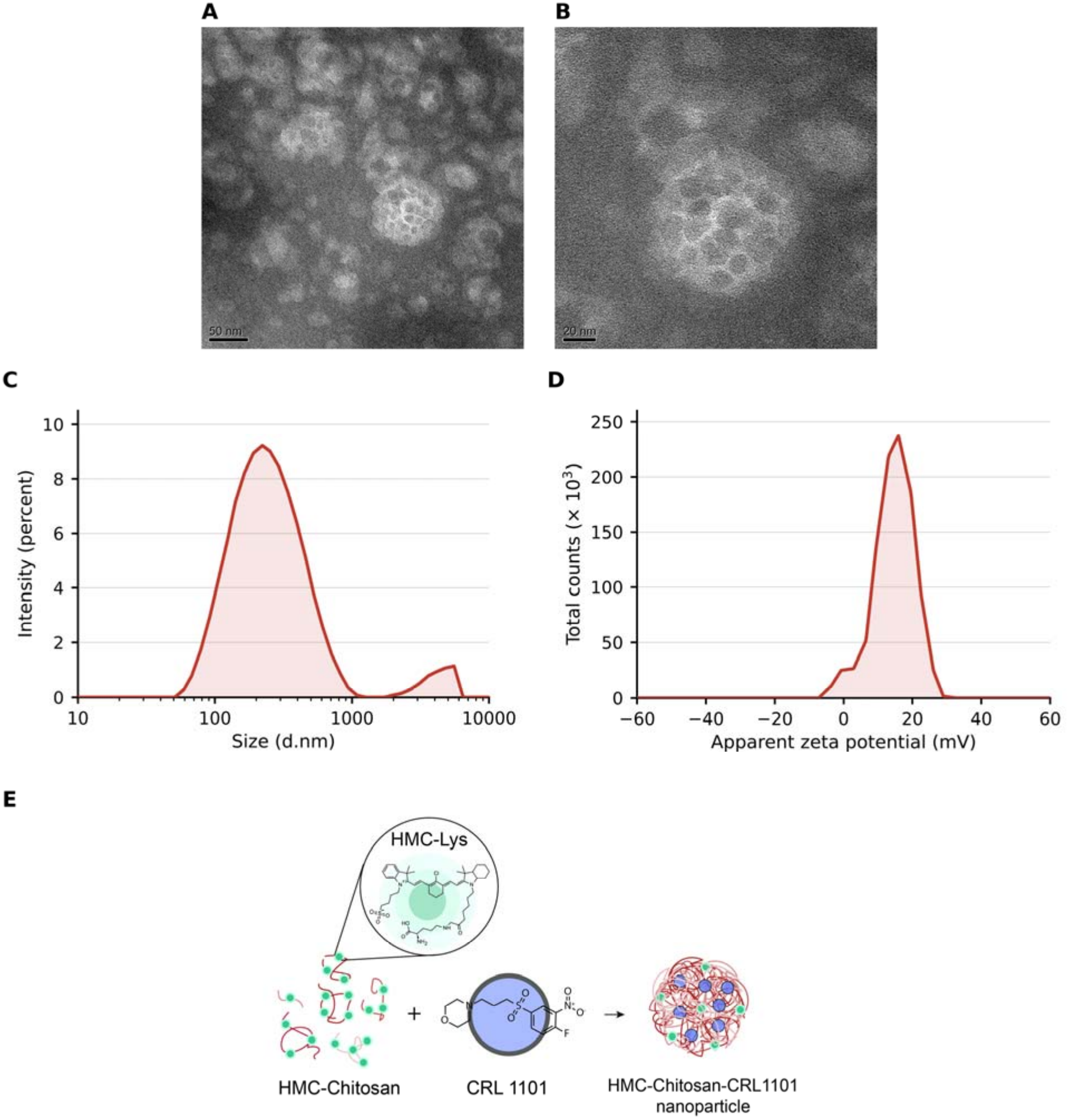
Physicochemical characterization of HMC–chitosan–CRL1101 nanoparticles. (A, B) Representative TEM images demonstrating spherical nanoparticle morphology with core–shell structure at low (scale bar 50 nm) and high (scale bar 20 nm) magnification. (C) DLS intensity distribution with a Z-average hydrodynamic diameter of 218.9 nm and PdI of 0.223. The software-reported diameter for the dominant intensity population was 271.3 nm (95.0% of scattering intensity); this value is not the visually estimated mode of the plotted curve. (D) Zeta potential distribution showing a positive surface charge (+14.5 mV). (E) Schematic illustration of HMC–chitosan–CRL1101 nanoparticle assembly via ionic gelation of HMC–chitosan with CRL1101. Data are represented as mean ± SD of three independent preparations.

Surface charge analysis revealed a zeta potential of +14.5 mV (Figure 1D), consistent with the cationic surface expected to support mucoadhesion and cellular uptake. The positive surface charge, derived from protonated chitosan amino groups, promotes prolonged nasal mucosal residence through electrostatic interaction with the negatively charged mucin glycoprotein network and facilitates subsequent cellular internalization. Colloidal stability was assessed over 7 days in phosphate-buffered saline (PBS) at 37 °C, showing less than 10% change in both particle size and zeta potential (n = 3, mean ± SD), supporting stability under these conditions.

In vitro release studies demonstrated a biphasic profile: an initial burst of approximately 30% release within the first 2 hours, followed by gradual sustained release reaching 85% cumulative release by 48 hours. This profile may help maintain therapeutic drug concentrations at the nasal epithelium and along transport pathways following each intranasal dose. Together, these measurements characterize the size, charge, stability, and drug-loading properties of the formulation (Figure 1A–E).

### RELA Is Overexpressed Across GBM Subtypes Without an associated Survival Difference

To assess the rationale for targeting RelA in GBM, we used Gene Expression Profiling Interactive Analysis (GEPIA) to examine RELA mRNA expression in GBM and normal brain tissue and across GBM molecular subtypes.^31^ RELA was overexpressed in GBM (n = 163) relative to normal brain tissue (n = 207; p < 0.05; Figure 2A). All four subtypes; Classical (n = 40), Mesenchymal (n = 55), Neural (n = 28), and Proneural (n = 37) also showed significant RELA overexpression relative to normal brain tissue (n = 207; p range: < 0.05 to < 0.001) (Figure 2A, B). A significant positive correlation was observed between RELA and EZH2 mRNA expression across GBM specimens (r = 0.40, p = 9 × 10 ; Figure 2D), showing an association between the two transcripts.

**Figure 2.**
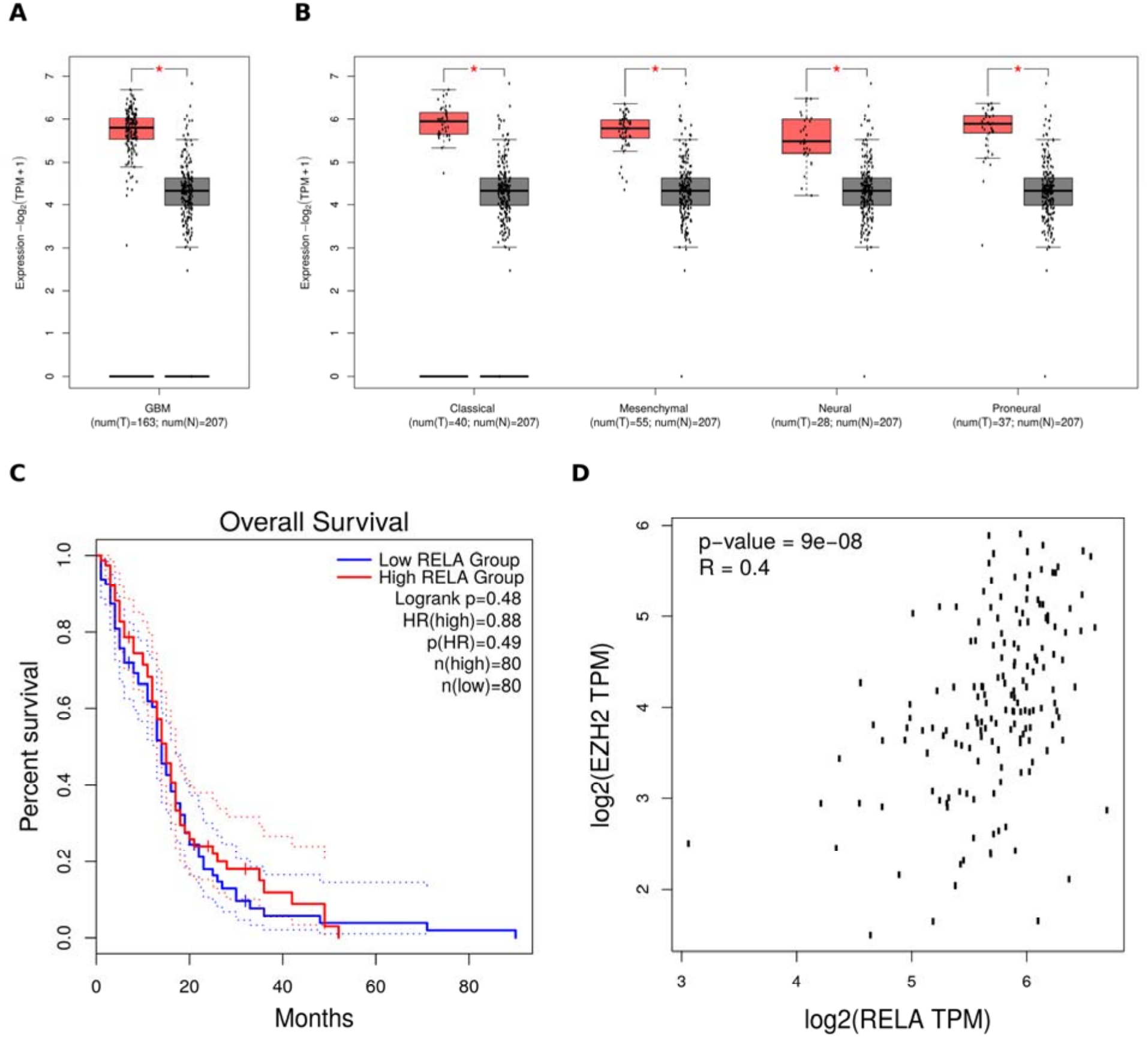
Clinical rationale for targeting RelA activation in glioblastoma. Analyses were performed using GEPIA.^31^ (A) RELA mRNA expression in GBM (n = 163) versus normal brain tissue (n = 207), demonstrating significant overexpression (p < 0.05). (B) RELA overexpression across all four GBM molecular subtypes—Classical (n = 40), Mesenchymal (n = 55), Neural (n = 28), and Proneural (n = 37)—relative to normal brain (n = 207; *p < 0.05 for all comparisons). (C) Kaplan–Meier overall survival analysis showing no significant difference between high and low RELA expression groups (log-rank p = 0.48; HR = 0.88, p = 0.49; n = 80 per group), indicating elevated RELA expression across subtypes without a significant survival association. (D) Significant positive correlation between RELA and EZH2 mRNA expression across GBM specimens (Pearson r = 0.40, p = 9 × 10 ).

Kaplan–Meier survival analysis revealed no significant association between RELA mRNA level and overall survival (log-rank p = 0.48; hazard ratio = 0.88, p = 0.49; Figure 2C). The absence of a survival association despite elevated RELA expression across subtypes suggests that transcript abundance alone may not identify patients most likely to benefit from RelA inhibition. These findings support the rationale for a pharmacodynamic strategy focused on inhibiting RelA nuclear translocation rather than expression-based patient stratification.

### CRL1101 Reduces GL261 Viability and NF-κB-Dependent Transcription and Associates with Tumor Cells In Vitro

Cytotoxic potency was assessed by dose–response viability assays in GL261 cells following 72-hour treatment (n = 4 biological replicates per concentration). Four-parameter logistic fitting with the lower asymptote left unconstrained yielded similar half-maximal inhibitory concentrations for the two formulations (free CRL1101, 8.75 µM; HMC–chitosan–CRL1101, 8.70 µM). An extra sum-of-squares F test showed that constraining logIC50 to a shared value did not degrade the fit (F(1,48) = 0.003, p = 0.95), indicating similar fitted potency for the two formulations (Figure 3A). The maximal effect differed between formulations. The fitted lower asymptote was 36.7% residual viability for free CRL1101 (95% confidence interval 33.9–39.5), but 5.9% for HMC–chitosan–CRL1101 (95% confidence interval 2.9–8.9), and constraining this parameter to a shared value degraded the fit markedly (F(1,48) = 165.8, p < 0.0001). Free drug reached a plateau beyond which higher concentrations produced no further reduction in viability, whereas the nanoparticle formulation reduced viability to approximately 6%. Two-way analysis of variance showed an interaction between formulation and concentration (F(7,48) = 34.3, p < 0.0001), and Šidák-corrected pairwise comparisons showed no significant difference at concentrations up to 5 µM and significant differences at 10, 20, 50, and 100 µM (p < 0.0001 at each of these four concentrations; asterisks in Figure 3A). The similar potency but greater maximal effect is consistent with improved intracellular delivery and the enhanced cellular internalization observed by fluorescence microscopy. Blank HMC–chitosan nanoparticles produced minimal toxicity at equivalent concentrations, supporting attribution of the reduction in viability to CRL1101 rather than the carrier. Because the transition region of the curve was sampled at only two concentrations, the fitted Hill slopes are steep, and the upper bound of the confidence interval for each IC50 could not be determined; the IC50 estimates should therefore be regarded as approximate, whereas the lower asymptote is more precisely estimated from four concentrations on the plateau.

**Figure 3.**
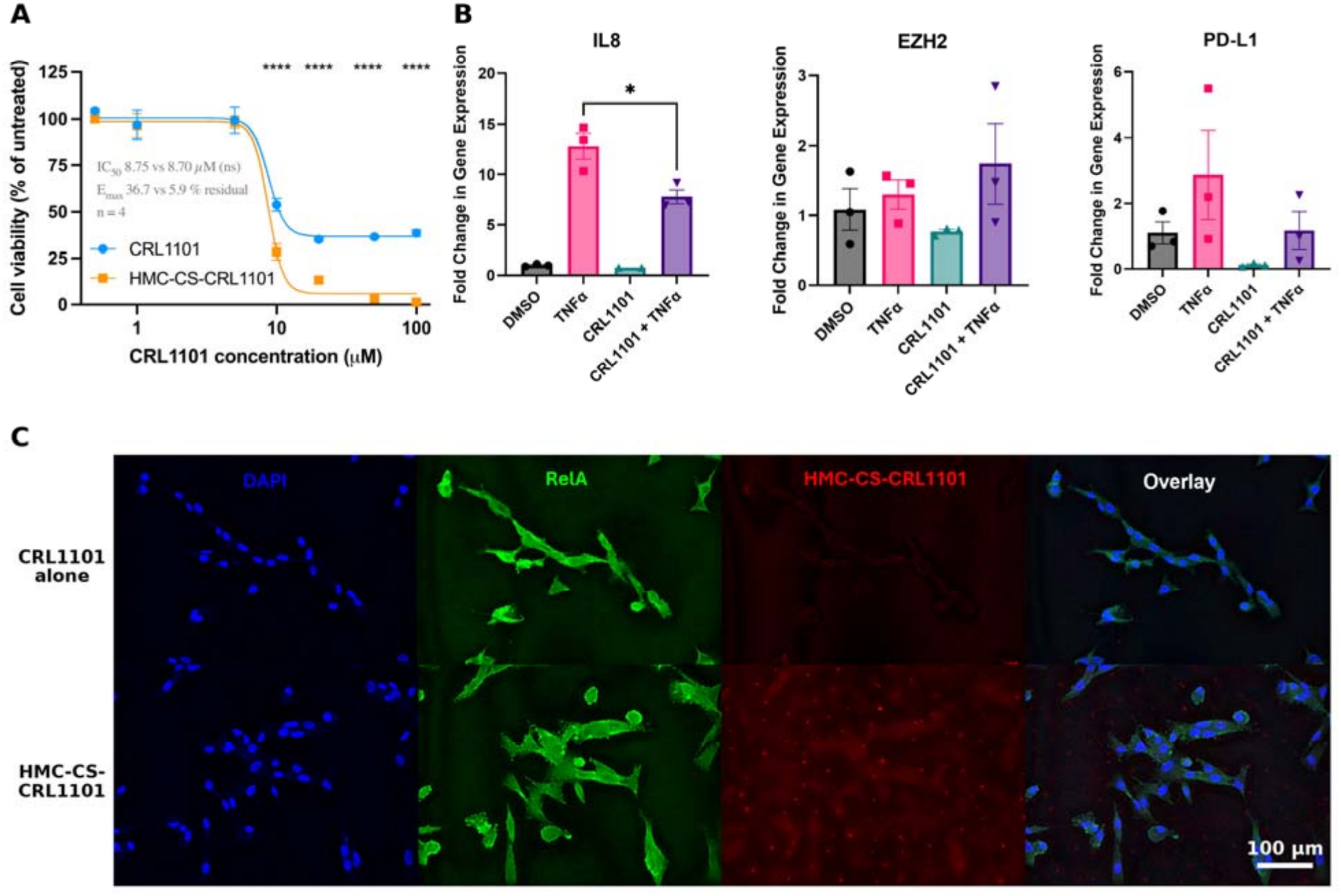
CRL1101 suppresses GL261 cell viability and NF-κB-dependent transcription in vitro. (A) Dose–response curves for free CRL1101 and HMC–chitosan–CRL1101 in GL261 cells (72-hour treatment; n = 4 per concentration), fitted by four-parameter logistic regression with the lower asymptote unconstrained. Half-maximal inhibitory concentrations did not differ significantly (8.75 vs 8.70 µM; extra sum-of-squares F test, F(1,48) = 0.003, p = 0.95), whereas the fitted lower asymptote differed markedly (36.7% vs 5.9% residual viability; F(1,48) = 165.8, p < 0.0001). Viability is expressed relative to untreated controls, and the curves are plotted from 0.5 µM because the untreated reference is 100% by definition. Asterisks denote comparisons between formulations at each concentration (two-way ANOVA with Šidák correction; ****p < 0.0001). (B) qRT-PCR quantification of NF-κB target genes (EZH2, PD-L1) in GL261 cells and of IL-8 in human U87 cells, treated with vehicle (DMSO), TNFα, CRL1101, or CRL1101 plus TNFα (n = 3 biological replicates; IL-8 CRL1101 group n = 2 owing to one undetermined well). TNFα induced IL-8 12.8-fold, and co-treatment with CRL1101 reduced this induction to 7.8-fold (*p = 0.028, prespecified unadjusted comparison). PD-L1 and EZH2 differences did not reach statistical significance. Data are represented as mean ± SEM. (C) Immunofluorescence images of GL261 cells showing DAPI (nuclear), RelA, HMC–chitosan–CRL1101 (near-infrared), and overlay channels after treatment with free CRL1101 (top row) or HMC–chitosan–CRL1101 (bottom row), showing cellular association and perinuclear localization of nanoparticle-associated fluorescence. Images were acquired by epifluorescence microscopy with a 20× objective. Scale bar, 100 µm.

We examined the effects of CRL1101 on NF-κB target gene transcription in GL261 cells (EZH2 and PD-L1) and in human U87 cells (IL-8). Tumor necrosis factor α (TNFα) stimulation produced a 12.8-fold induction of IL-8, an NF-κB-responsive chemokine (p = 0.0008 versus vehicle). Co-treatment with CRL1101 reduced this induction to 7.8-fold, a reduction in the prespecified comparison between TNFα alone and TNFα plus CRL1101 (p = 0.028, unadjusted planned comparison; one-way ANOVA across all four conditions, F(3,7) = 49.9, p < 0.0001; Figure 3B). CRL1101 alone also lowered basal programmed death-ligand 1 (PD-L1) transcription from 1.09 to 0.12 relative units (p = 0.047), consistent with reduced constitutive NF-κB activity at this immune checkpoint ligand; however, the overall ANOVA for PD-L1 did not reach significance (F(3,8) = 2.24, p = 0.16), and TNFα-induced PD-L1 expression was not significantly attenuated, so this finding remains exploratory. EZH2 transcription was not altered by any condition (ANOVA F(3,8) = 1.42, p = 0.31), and TNFα did not significantly induce it in this system, indicating that the RELA–EZH2 association observed in patient tumors (Figure 2D) was not reflected in an acute EZH2 response under these conditions. Representative fluorescence images of GL261 cells showed cytoplasmic and perinuclear localization of HMC–chitosan–CRL1101-associated signal. Overlay imaging showed spatial correspondence between HMC nanoparticle signal (red channel) and RelA/p65 immunofluorescence (green channel; Figure 3C). These observations indicate cellular association of the fluorescent carrier; they do not directly measure intracellular CRL1101 concentrations.

### In Vivo Brain Delivery and Target Engagement

To assess brain-associated distribution after intranasal administration, we performed near-infrared (NIR) fluorescence imaging of GL261 tumor-bearing mice 4 hours after intranasal administration of PBS or HMC-labeled nanoparticles, with both animals imaged at identical camera and laser settings. Diffuse whole-body signal, representing tissue autofluorescence, was present in both animals, whereas cranial enrichment was seen only after nanoparticle administration, with no corresponding enrichment over the thorax or abdomen (Figure 4A, B). This distribution pattern supports brain-directed accumulation after intranasal administration, although fluorescence imaging alone does not quantify systemic exposure to CRL1101.

**Figure 4.**
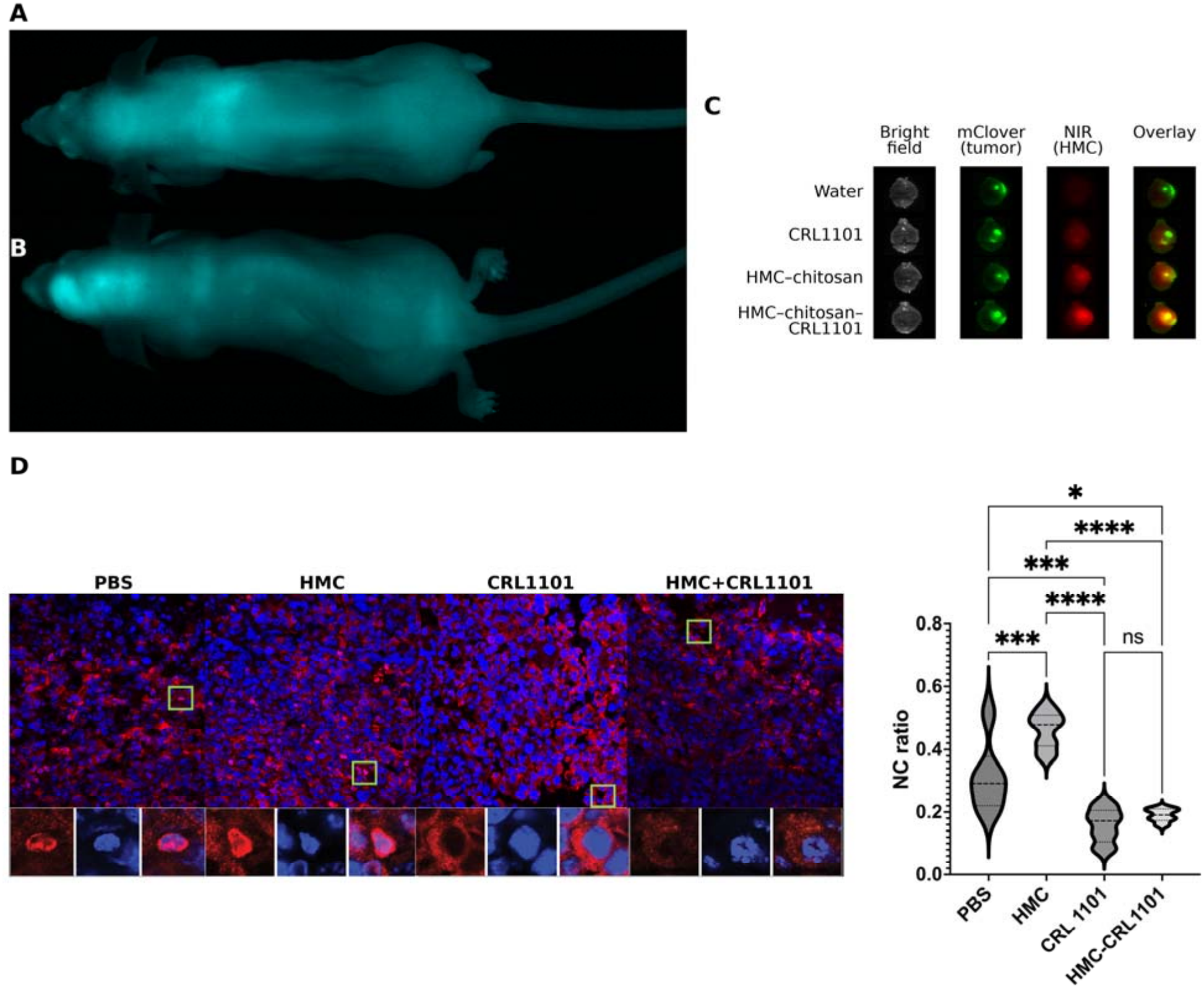
Brain-associated fluorescence and intratumoral RelA localization following intranasal administration. (A, B) Whole-body NIR fluorescence imaging 4 hours after intranasal administration of PBS (A) or HMC–chitosan nanoparticles (B). Both images were acquired at identical camera and laser settings (frame exposure 3.3 ms, single frame, laser power 172/255) and are displayed on the same scale. Diffuse whole-body signal is tissue autofluorescence and is present in both; cranial enrichment is seen only in the nanoparticle-treated animal. (C) Ex vivo fluorescence imaging of intact whole brains from water, CRL1101, HMC–chitosan, and HMC–chitosan–CRL1101 groups (brightfield, mClover/tumor signal, NIR/HMC signal, and overlay channels), showing spatial correspondence between tumor and nanoparticle signals (yellow overlay) in HMC-containing groups. (D) Confocal immunofluorescence of orthotopic tumor sections (PBS, HMC, CRL1101, HMC+CRL1101) showing RelA (red) and DAPI (blue) with high-magnification insets. Images were acquired on a Nikon AX confocal microscope at 2048 × 2048 pixels (0.144 µm per pixel); representative fields are shown. Violin plot shows the RelA nuclear-to-cytoplasmic ratio per field (n = 6–10 fields per group from 3 animals); both CRL1101 and HMC–chitosan–CRL1101 reduced the ratio relative to PBS and to blank HMC–chitosan, while blank HMC–chitosan itself gave a higher ratio than PBS (one-way ANOVA with Tukey’s post-hoc correction; ****p < 0.0001, ***p < 0.001, *p < 0.05). No significant difference was observed between the CRL1101 and HMC–chitosan–CRL1101 arms (p > 0.05; ns).

Ex vivo fluorescence imaging of intact whole brains at 24 hours showed spatial correspondence between nanoparticle-associated signal and the tumor region. PBS controls and animals receiving free CRL1101 showed no HMC fluorescence, as expected. In both HMC–chitosan groups, red HMC signal overlapped with the green tumor-associated mClover signal, producing yellow regions in the merged images (Figure 4C). Tumor vascular permeability and the uptake mechanisms described for HMC dyes may contribute to this distribution.^4,29,30^ Their respective contributions were not tested in this study.

We assessed intratumoral pharmacodynamic target engagement by quantifying RelA nuclear localization in tumor tissue sections by confocal immunofluorescence and CellProfiler-based image analysis. PBS controls had a mean nuclear-to-cytoplasmic RelA ratio of 0.310 ± 0.046 (mean ± SEM; Figure 4D), indicative of constitutively active NF-κB signaling, and blank HMC–chitosan produced a higher ratio of 0.462 ± 0.018 (p = 0.0007 versus PBS), indicating that the carrier alone did not reduce nuclear RelA. Against both controls, free CRL1101 and HMC–chitosan–CRL1101 reduced the ratio, to 0.158 ± 0.018 and 0.190 ± 0.008, respectively (one-way ANOVA F(3,27) = 39.4, p < 0.0001; Tukey post-hoc versus PBS p = 0.0009 and p = 0.020, versus HMC–chitosan p < 0.0001 for both; n = 6–10 fields per group from 3 animals per group). RelA nuclear exclusion did not differ significantly between the free CRL1101 and HMC–chitosan–CRL1101 arms. These data show reduced intratumoral RelA nuclear localization after intranasal CRL1101 administration, consistent with its proposed mechanism of action in vivo.

### Therapeutic Efficacy and Survival in Orthotopic GBM Model

We evaluated the therapeutic efficacy of intranasal HMC–chitosan–CRL1101 in an orthotopic GL261-mClover-luciferase syngeneic glioblastoma model in immunocompetent C57BL/6 mice. Following stereotactic tumor implantation, animals were randomized into four arms: PBS (n = 7), HMC–chitosan (n = 8), free CRL1101 (n = 8), and HMC–chitosan–CRL1101 (n = 8). Eight animals were excluded from the final analysis before any outcome assessment for two prespecified reasons: absence of tumor engraftment detectable by bioluminescence imaging, and death during isoflurane anesthesia for imaging before engraftment could be confirmed. No animal was excluded for a treatment-related reason, and no exclusion was based on survival time or response. The final analysis cohort comprised 23 animals: PBS (n = 5), HMC–chitosan (n = 4), free CRL1101 (n = 7), and HMC–chitosan–CRL1101 (n = 7). Intranasal treatment was administered twice daily from day 3 through day 28 post-implantation, with tumor burden monitored weekly by bioluminescence imaging and survival as the primary endpoint (Figure 5A).

**Figure 5.**
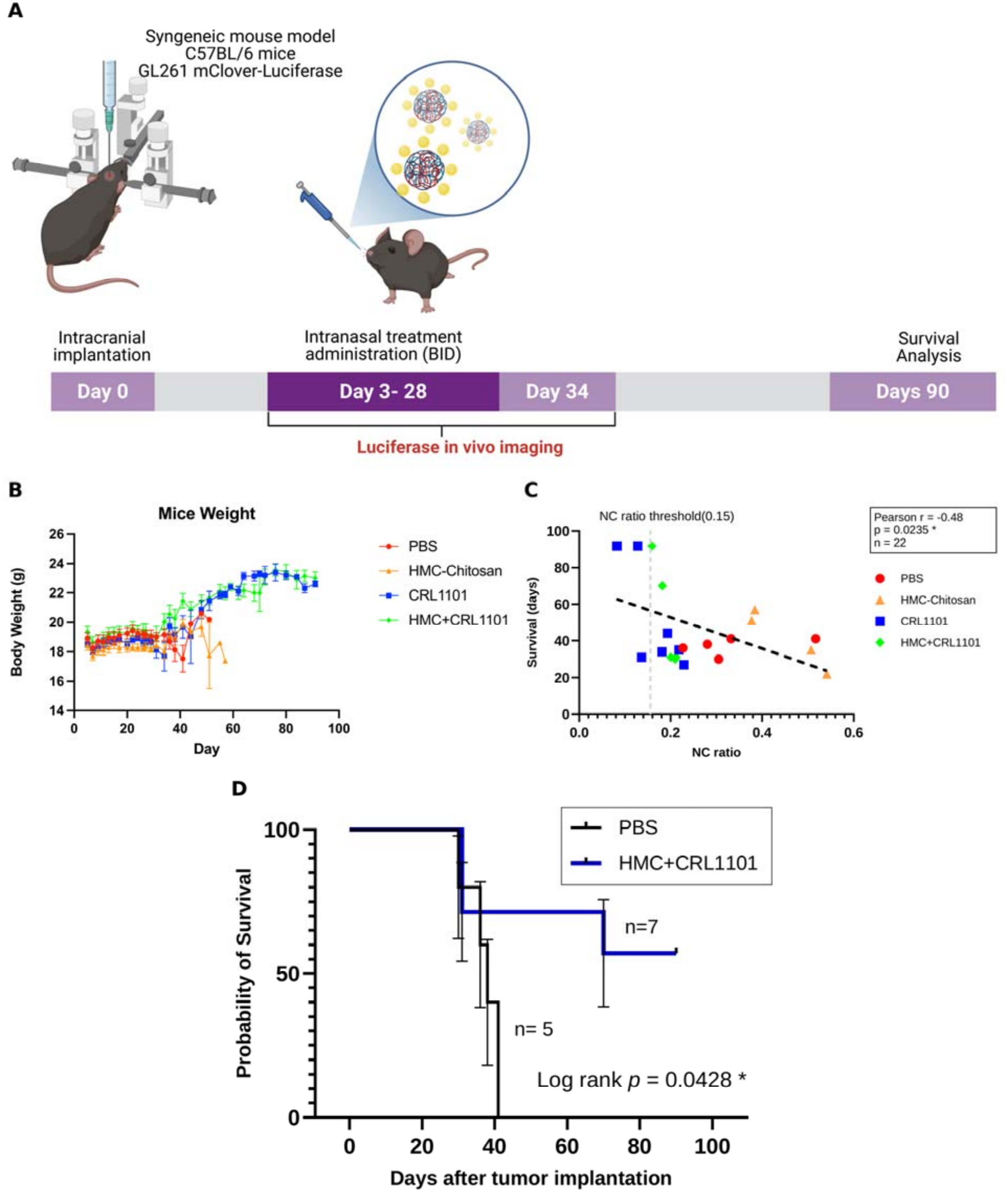
Intranasal HMC–chitosan–CRL1101 reduces intratumoral RelA nuclear localization and prolongs survival. (A) Experimental timeline showing orthotopic GL261-mClover-luciferase tumor implantation (Day 0), twice-daily intranasal treatment (Days 3–28), luciferase-based tumor monitoring (through Day 34), and survival analysis endpoint (Day 90). (B) Longitudinal body weight profiles across all treatment groups over the 90-day study period, showing no significant between-group differences in body weight. (C) Scatter plot of intratumoral RelA nuclear-to-cytoplasmic (NC) ratio versus individual survival time (n = 22; one animal excluded due to unavailable NC ratio data). The dotted vertical line marks an NC ratio of 0.15 for visual reference; no threshold-based efficacy analysis is reported, and a predictive cutoff has not been established. Pearson correlation analysis revealed a significant negative association (r = −0.48, 95% CI: −0.75 to −0.07, p = 0.0235), showing an association between intratumoral RelA localization and survival. (D) Kaplan–Meier survival curves for PBS (n = 5), HMC–chitosan vehicle (n = 4), free CRL1101 (n = 7), and HMC–chitosan–CRL1101 (n = 7). PBS and HMC–chitosan vehicle groups showed no significant survival difference (p > 0.05; ns). HMC–chitosan–CRL1101 significantly prolonged survival compared with PBS controls (log-rank p = 0.0428; *), with 57.1% (4/7) of animals surviving to day 90. Free CRL1101 monotherapy was associated with long-term survival (42.9%; 3/7 at day 90). Data are represented as mean ± SEM unless otherwise indicated. See also Figure S1 for the animal disposition flow diagram.

Kaplan–Meier analysis demonstrated no significant survival difference between the PBS and HMC–chitosan vehicle groups (log-rank p > 0.05), indicating no detectable survival benefit from the carrier alone. In contrast, the HMC–chitosan–CRL1101 group showed significantly prolonged survival compared with PBS controls (log-rank p = 0.0428; Figure 5D), with 4 of 7 animals (57.1%) surviving to day 90 versus no long-term survivors among PBS controls (0/5). Free CRL1101 monotherapy was associated with 3 of 7 animals (42.9%) surviving to day 90. A log-rank test for trend across all four arms ordered by therapeutic intensity (PBS < HMC–chitosan < free CRL1101 < HMC–chitosan–CRL1101) yielded p = 0.0224, supporting an ordered trend across treatment groups.

Safety and tolerability were assessed by longitudinal body weight monitoring throughout the 90-day study period. No significant differences in body weight were observed between treatment groups. Similar weight changes during days 0–40 across all groups, including PBS controls, were consistent with effects of tumor burden and surgical recovery. No treatment-related adverse effects, behavioral abnormalities, or signs of nasal irritation were observed, consistent with the absence of overt toxicity in the measures assessed (Figure 5B).

### Correlation of survival to RelA nuclear-to-cytoplasmic ratio

To examine the relationship between molecular target engagement and therapeutic outcome, we correlated RelA nuclear-to-cytoplasmic (NC) ratio with individual animal survival times across treatment groups. Pearson correlation analysis showed a negative correlation (r = −0.48, 95% CI: −0.75 to −0.07, p = 0.0235, n = 22; one sample excluded because the NC ratio was unavailable), indicating that lower RelA nuclear localization was associated with longer survival. Both CRL1101-containing arms clustered at the low end of the NC-ratio distribution (free CRL1101, 0.082–0.229; HMC–chitosan–CRL1101, 0.159–0.212), whereas PBS and HMC–chitosan controls occupied the upper end (0.201–0.517 and 0.377–0.541 respectively), and survival varied inversely across this range (Figure 5C, D).

## Discussion

Intranasal HMC–chitosan–CRL1101 reduced intratumoral RelA nuclear localization and prolonged survival in an immunocompetent orthotopic GBM model. Together, the imaging and pharmacodynamic findings support further investigation of brain-directed CRL1101 delivery. The association between RelA localization and survival warrants evaluation in independent cohorts.

The BBB limits drug delivery to GBM, particularly in infiltrating tumor regions.^3,32^ Intranasal administration offers an alternative through olfactory and trigeminal pathways.^8,9,33^ Here, NIR imaging showed cranial enrichment of nanoparticle-associated signal, and ex vivo imaging showed overlap with the tumor-associated mClover signal. These observations support brain-directed, tumor-associated accumulation but do not quantify CRL1101 concentrations in tumor or plasma. Vascular permeability, OATP-associated uptake, and albumin-related processes are possible contributors to the distribution of HMC-containing carriers.^4,29,30^ Direct comparisons and transporter studies are needed to determine their roles in this formulation.

Chitosan offers properties useful for intranasal formulation, including biodegradability, cationic charge, and mucoadhesion, and can be formulated by ionic gelation.^27,28^ The release profile observed here, with approximately 85% drug release over 48 hours, may support prolonged exposure after each dose, although local drug concentrations were not measured. Blank HMC–chitosan nanoparticles showed little toxicity in the measures assessed and no detectable survival benefit. These observations support further study of the carrier but do not establish its safety for repeated intranasal use.

Particle size is an important determinant of nose-to-brain transport. The Z-average hydrodynamic diameter of 218.9 nanometers falls within the 100 to 300 nanometer range investigated for nose-to-brain delivery. However, the polydispersity index of 0.223 and the minor aggregate population indicate heterogeneity. This heterogeneity may affect nasal transport and clearance, which were not quantified for individual particle populations. Narrowing the size distribution is therefore a useful target for formulation optimization. Varying the chitosan-to-tripolyphosphate ratio, cross-linking time, and post-preparation filtration would allow direct comparison of narrower distributions and their transport efficiency.

NF-κB signaling contributes to cancer-cell survival, invasion, angiogenesis, and immune evasion.^34^ IL-8-mediated inflammation and EZH2-associated stem-cell maintenance are among the processes relevant to tumor progression and treatment resistance.^35,36^ In this study, CRL1101 attenuated TNFα-induced IL-8 transcription in human U87 cells. The reduction in basal PD-L1 was exploratory, and EZH2 expression was unchanged. These results support a transcriptional effect on the pathway while showing that the measured targets did not respond uniformly.

The clinical experience with bortezomib-containing therapy and sulfasalazine illustrates the challenges of translating NF-κB-directed approaches to glioma.^18,19^ Normal immune functions create a rationale for limiting systemic inhibition, but the causes of clinical failure cannot be assigned solely to immune suppression.^16,21,22^ Here, intranasal HMC–chitosan–CRL1101 reduced the intratumoral RelA nuclear-to-cytoplasmic ratio from 0.310 in PBS controls to 0.190, a 39% reduction. Direct pharmacokinetic and pharmacodynamic comparisons are needed to determine whether intranasal delivery improves tumor exposure or limits systemic effects relative to systemic administration.

Free CRL1101 and HMC–chitosan–CRL1101 had similar half-maximal inhibitory concentrations but differed in their maximal effects. Free CRL1101 reached a plateau at approximately 37% residual viability, whereas the nanoparticle formulation reduced viability to below 6%. The greater maximal effect may reflect altered intracellular delivery or retention, but carrier-associated fluorescence does not directly quantify intracellular drug concentrations. Limited cellular entry may explain the free-drug plateau, although this mechanism was not directly tested. In vivo, free CRL1101 and the nanoparticle formulation reduced the RelA nuclear-to-cytoplasmic ratio to levels that did not differ significantly (0.158 versus 0.190; p = 0.79). Long-term survival differed by only one animal between the active treatment arms, the difference was not statistically significant, and the study was not powered to detect a difference of this magnitude. These data therefore do not establish a survival advantage for encapsulation over intranasally administered free drug. The carrier increased maximal cytotoxicity in vitro and provided an imaging signal associated with cells and intracranial tumors. An adequately powered head-to-head study is needed to determine whether the in vitro advantage translates into improved survival. Long-term survival in the intranasal free-CRL1101 arm also supports further investigation of the delivery route.

HMC–chitosan–CRL1101 prolonged survival compared with PBS controls (log-rank p = 0.0428), with 57.1% of treated animals alive at day 90. Lower intratumoral RelA nuclear-to-cytoplasmic ratios were associated with longer survival. This exploratory association does not establish causality or predictive validity. The study did not include a temozolomide comparator and therefore does not establish superiority over standard chemotherapy.

This study has several limitations. First, although the GL261 model provides an immunocompetent platform for proof-of-concept studies, it does not fully capture the genetic diversity and therapeutic resistance of human glioblastoma; validation in additional models, including patient-derived xenografts, would strengthen translational confidence. Second, while imaging supported preferential brain association, CRL1101 concentrations in brain, tumor, and plasma were not measured; quantitative pharmacokinetic studies are needed for dose optimization and to determine systemic exposure. Third, the proposed contribution of heptamethine cyanine to tumor-selective accumulation through organic anion transporting polypeptide interaction is a hypothesis based on the observed distribution rather than a directly demonstrated mechanism; a comparison against chemically matched nanoparticles lacking the heptamethine cyanine moiety, together with transporter blockade or knockdown, is required to establish this mechanism and would clarify the contribution of HMC. Fourth, safety assessment was limited to longitudinal body weight and behavioral observation; histopathological evaluation of the nasal mucosa after repeated dosing, which is the tissue receiving the highest local exposure, was not performed, and cytotoxicity was not evaluated in non-malignant cells, leaving the therapeutic index of the formulation undefined. Fifth, drug release was characterized under a single set of conditions; because the formulation encounters the mildly acidic nasal surface, physiological extracellular pH, and the acidic tumor microenvironment in sequence, release behavior across this range and formal fitting to established kinetic models would provide a more complete mechanistic picture. Sixth, although RelA inhibition may affect the tumor immune microenvironment, and a reduction in basal PD-L1 transcription was observed in vitro, immune cell composition and function were not assessed in vivo. Finally, group sizes were small and unequal after predefined exclusions, and no prospective power calculation was performed. Pairwise survival comparisons and the correlation with RelA localization are exploratory. The Pearson analysis does not account for survival censoring or establish an association independent of treatment assignment. Confirmation in an adequately powered cohort, with engraftment verified before randomization and analysis accounting for censoring and treatment group, is needed.

Further development will require formulation, pharmacokinetic, and safety studies. Intranasal administration is already clinically established for multiple central nervous system-acting drugs, supporting the feasibility of the route. Key development steps include optimization for human nasal anatomy, scalable manufacturing with consistent particle characteristics, stability and shelf-life studies, repeat-dose toxicology including nasal histopathology, and pharmacokinetic evaluation in larger animal models. Mechanistically, the attenuation of TNFα-induced IL-8 supports an effect on canonical NF-κB-dependent transcription, and the reduction in basal PD-L1 transcription, although exploratory at the sample size used here, provides a rationale to investigate combinations with immune checkpoint inhibition. Given the role of RelA in mediating resistance to chemotherapy and radiotherapy, combinations with temozolomide and radiation therapy should also be evaluated.

In summary, intranasal CRL1101 formulated in HMC–chitosan nanoparticles engaged its intended target within intracranial tumors and extended survival in an immunocompetent orthotopic glioblastoma model. Quantification of drug exposure, confirmation of the pharmacodynamic–survival association in independent cohorts, and repeated-dose safety evaluation are the next steps required before clinical development.

## Materials and Methods

### Cell Culture and Reagents

GL261 murine glioblastoma cells were cultured in Dulbecco’s Modified Eagle Medium (DMEM; Gibco, Thermo Fisher Scientific, Waltham, MA, USA) supplemented with 10% fetal bovine serum and 1% penicillin–streptomycin. Cell lines were authenticated by short tandem repeat profiling and routinely tested for mycoplasma contamination. U87 human glioblastoma cells were cultured under the same conditions and were used for the IL-8 transcript analysis.

### Preparation of HMC–Chitosan–CRL1101 Nanoparticles

Chitosan (medium molecular weight, 190–310 kDa, 75–85% deacetylation; Sigma-Aldrich, St. Louis, MO, USA) was dissolved in 1% acetic acid at 2 mg/mL. HMC-COOH (10 mg) was activated with 1-ethyl-3-(3-dimethylaminopropyl)carbodiimide (EDC; 19.2 mg) and N-hydroxysuccinimide (NHS; 11.5 mg) in N,N-dimethylformamide (DMF) for 2 hours and then added dropwise to the chitosan solution. The reaction was carried out for 24 hours under a nitrogen atmosphere. HMC–chitosan–CRL1101 nanoparticles were formed by ionic gelation. Briefly, HMC–chitosan solution (5 mL, 1 mg/mL) was added dropwise to sodium tripolyphosphate (TPP) solution (2 mL, 0.5 mg/mL) under magnetic stirring (800 rpm), with a TPP-to-chitosan mass ratio of 1:4. CRL1101 (5 mg) dissolved in dimethyl sulfoxide (DMSO; 100 µL) was added before TPP addition. Drug encapsulation efficiency was determined by high-performance liquid chromatography (HPLC) analysis after separation by ultracentrifugation.

### Physicochemical Characterization of Nanoparticles

Particle size, polydispersity index (PdI), and zeta potential were measured by dynamic light scattering (DLS) using a Zetasizer Nano ZS (Malvern Panalytical, Malvern, UK). Measurements were performed in triplicate at 25 °C. Transmission electron microscopy (TEM) was conducted using a JEOL JEM-2100F microscope (JEOL, Tokyo, Japan) operated at 200 kV following negative staining with 2% uranyl acetate. Drug encapsulation efficiency and loading capacity were quantified by disrupting the nanoparticles with 0.1 M HCl, neutralizing with NaOH, extracting with methanol, and analyzing by HPLC-UV (λ = 280 nm). Colloidal stability was assessed by monitoring particle size and zeta potential in PBS at 37°C over 7 days (n = 3).

### In Vitro Assays

Cell viability was evaluated in GL261 cells seeded at 5 × 10³ cells per well in 96-well plates. Cells were treated with free CRL1101 or HMC–chitosan–CRL1101 at 0, 0.5, 1, 5, 10, 20, 50, and 100 µM for 72 hours (n = 4 biological replicates per concentration). Viability was assessed using the CellTiter 96 Aqueous One Solution assay (Promega, Madison, WI, USA), with absorbance measured at 490 nm and values normalized to untreated controls. Dose–response data were fitted by four-parameter logistic regression in GraphPad Prism 9 (GraphPad Software, San Diego, CA, USA) with an unconstrained lower asymptote to capture differences in maximal effect. For molecular analyses, GL261 cells (EZH2, PD-L1) and human U87 cells (IL-8) were treated with vehicle (DMSO), TNFα (100 ng/mL), CRL1101 (5 µM), or CRL1101 plus TNFα (n = 3 biological replicates per condition). Total RNA was extracted and reverse-transcribed, and quantitative RT-PCR was performed for IL-8, EZH2, and PD-L1 with GAPDH as the reference gene. Relative expression was calculated by the 2^-ΔΔCt method using the mean ΔCt of the vehicle group as calibrator. Wells returning an undetermined Cq were excluded from the corresponding group. Conditions were compared by one-way analysis of variance; the comparison between TNFα alone and TNFα plus CRL1101 was prespecified and is reported without adjustment for multiplicity.

### Bioinformatics Analysis

Figure 2 analyses were performed using GEPIA (Gene Expression Profiling Interactive Analysis; http://gepia.cancer-pku.cn/), a web-based platform integrating expression data from The Cancer Genome Atlas (TCGA) and the Genotype-Tissue Expression (GTEx) project.^31^ We examined RELA expression in GBM and normal brain tissue and across GBM molecular subtypes, its association with overall survival, and its correlation with EZH2 expression. Expression values are displayed as log2(TPM + 1); sample sizes and statistical results are shown in Figure 2.

### Animal Models and In Vivo Procedures

All animal procedures were approved by the Cedars-Sinai Institutional Animal Care and Use Committee (IACUC Protocol #008158) and conducted in accordance with NIH and ARRIVE 2.0 guidelines. Female C57BL/6 mice (6–8 weeks old) were used for all in vivo experiments. All procedures were conducted under institutional oversight to minimize animal suffering and reduce the number of animals used. Animals were randomly allocated to treatment groups after tumor implantation, and investigators who performed image acquisition and quantification were blinded to group allocation. All procedures were conducted under institutional oversight to minimize animal suffering and reduce the number of animals used. Orthotopic tumors were established by stereotactic implantation of GL261-mClover-luciferase cells (4 × 10 cells in 2 µL PBS). Intranasal treatment was initiated on day 3 post-implantation and administered twice daily until day 28. Treatment groups included PBS, HMC–chitosan, free CRL1101 (2 mg/kg), and HMC–chitosan–CRL1101 (2 mg/kg CRL1101 equivalent). Tumor burden was monitored by bioluminescence imaging, and nanoparticle biodistribution by near-infrared fluorescence imaging, both on an IVIS in vivo imaging system (PerkinElmer, Waltham, MA, USA). Ex vivo fluorescence imaging of intact whole brains was performed to evaluate spatial correspondence between tumor and nanoparticle signals. A total of 31 mice were implanted and randomized into four treatment groups. Exclusion criteria were prespecified and applied after randomization, before any outcome assessment: absence of tumor engraftment detectable by IVIS bioluminescence imaging, and death from isoflurane anesthesia given for imaging, before engraftment could be confirmed. The remaining animals formed the final cohort for survival analysis.

### Immunofluorescence, Survival, and Statistical Analyses

RelA target engagement was assessed by immunofluorescence staining of brain tumor sections, with quantification of nuclear-to-cytoplasmic RelA fluorescence ratios using CellProfiler software. Images were acquired on a Nikon AX confocal microscope (Nikon Instruments, Tokyo, Japan) with a galvano scanner in unidirectional mode (2048 × 2048 pixels, 0.144 µm per pixel; pinhole 36.9 µm; pixel dwell time 1.0 µs), using 405, 488, 561 and 640 nm excitation lines with channels collected in two sequential passes to limit spectral crosstalk. RelA localization was quantified in 6–10 fields per group from three animals per group for the between-group comparison in Figure 4D, in which the field was the unit of analysis. For the correlation between RelA localization and survival, field values were averaged to give one value per animal, and the animal was the unit of analysis. Survival was analyzed by the Kaplan–Meier method with log-rank (Mantel–Cox) testing; animals alive at the day 90 endpoint were censored at that time. The association between RelA nuclear localization and survival was examined using exploratory Pearson correlation analysis. Because four arms were compared, pairwise log-rank comparisons are reported without correction for multiplicity and are considered exploratory; the log-rank test for trend across arms ordered by therapeutic intensity is reported as the prespecified ordered analysis. Cell viability dose–response data were compared by two-way analysis of variance with Šidák correction for multiple comparisons. IC50 and lower-asymptote values were derived by four-parameter logistic regression with the lower asymptote unconstrained, and the two formulations were compared on logIC50 and on the lower asymptote separately. Gene expression data were compared by one-way analysis of variance with correction for multiple comparisons. Group sizes were determined by the number of animals meeting predefined engraftment criteria rather than by a prospective power calculation, and the study was not powered to detect differences between the free CRL1101 and HMC–chitosan–CRL1101 arms. All data are presented as mean ± SD or SEM as indicated in the figure legends. Statistical significance was defined as p < 0.05, and analyses were performed using GraphPad Prism 9 (GraphPad Software, San Diego, CA, USA).

## Data Availability

Data supporting the reported findings are presented in the article and its Supplemental Information. Animal-level data underlying the survival analysis, bioluminescence imaging measurements, and RelA nuclear-to-cytoplasmic ratio quantification are available from the corresponding author upon reasonable request. Source immunofluorescence images and the CellProfiler pipeline are also available upon reasonable request.

## Acknowledgments

We thank the Cedars-Sinai Biomanufacturing Center for technical assistance with nanoparticle characterization, the Imaging Core for confocal microscopy support, and the Animal Research Core for excellent animal care. This work was supported by a grant from the Don Levin Trust and a sponsored research grant from Kairos Pharma, Los Angeles, CA, USA. No other institutional or corporate funding was received.

## Author Contributions

W.H.K.: Investigation, Methodology, Data curation, Formal analysis, Writing—original draft. S.Y.: Methodology, Data curation, Formal analysis. H.W.: Investigation, Methodology, Data curation. T.D.A.: Investigation, Methodology, Writing—review & editing, Supervision. K.D.: Investigation, Methodology. M.E.T.L.: Investigation. M.M.: Investigation. L.I.: Methodology, Data curation. J.D.R.: Conceptualization, Supervision. R.M.: Conceptualization, Supervision. J.S.Y.: Conceptualization, Supervision, Funding acquisition, Writing—review & editing.

---

**Figure S1.**
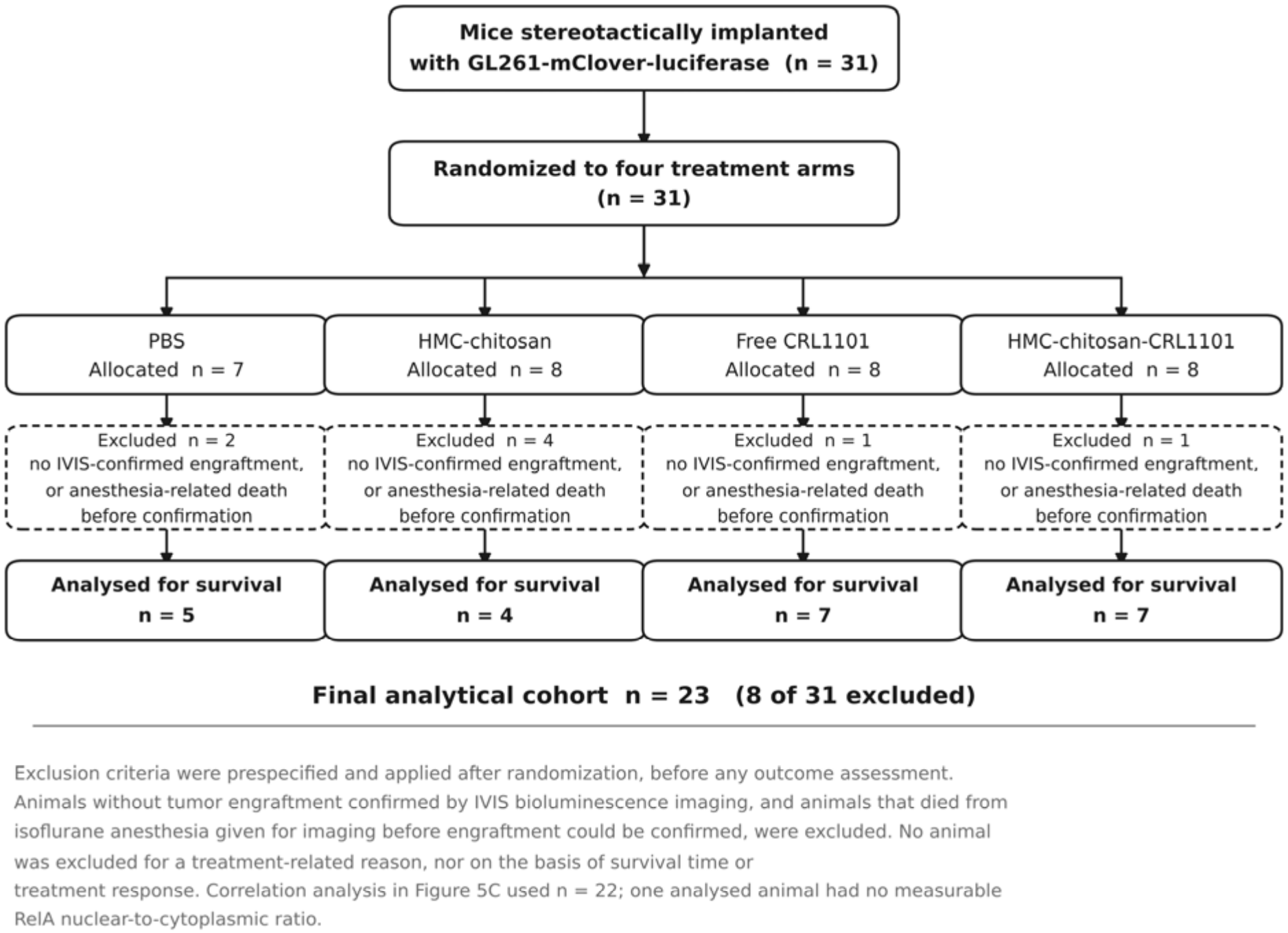
**Animal allocation and disposition. Related to Figure 5.**

